# Pharmacological Amelioration of Ciliary Defects in Short-Rib Thoracic Dysplasia Patient-Derived Cells

**DOI:** 10.64898/2026.12.13.773708

**Authors:** Thomas V. Gimeno, Ankur A. Gholkar, Mai Abdusamad, Xiaoxuan Zhang, Claire Nocon, Lisette Nevarez, Daniel H. Cohn, Jorge Z. Torres

## Abstract

Primary cilia, cell surface antennas, are critical for signal transduction pathways, such as Sonic hedgehog (SHH), and regulate many physiological processes crucial for development. Important to the function of primary cilia is the anterograde and retrograde transport along the cilia microtubule-based axoneme by the intraflagellar transport (IFT) machinery. Mutation or misregulation of IFT components has been linked to short-rib thoracic dysplasia (SRTD), a group of rare, inherited bone disorders (skeletal ciliopathies) that are characterized by defective primary cilia. Severe forms of SRTD can be fatal at birth, while milder forms are compatible with survival. However, SRTD survivors often develop secondary ciliopathies like nephronophthisis and retinal degeneration. Currently, there is a great need to develop therapies to ameliorate SRTD non-lethal ciliopathies. Previously, we showed that fibroblasts derived from a SRTD patient harboring compound heterozygous mutations in the IFT-B complex component IFT52 displayed a decrease in ciliogenesis, and ciliated cells formed overall shorter cilia. Here, we show that the small molecule MI-181 is able to restore cilia length and increase ciliation in IFT52-mutant SRTD fibroblasts. Further, MI-181 increased the levels of the SHH signaling factor pSmo within the cilia of IFT52-mutant SRTD fibroblasts. Our study provides proof of concept that MI-181 ameliorates SRTD fibroblast ciliogenesis, ciliary size, and signaling defects, offering a potential path forward for developing treatments to address SRTD patient non-lethal ciliopathies.

## INTRODUCTION

Primary cilia extend from the surface of most human cells and are comprised of a core axoneme structure, composed of nine microtubule doublets arranged in a circular array, and a membrane sheath that together form an antennae-like organelle*^1^*. Primary cilia are critical for sensing the extracellular environment, signal transduction, and cellular homeostasis*^1^*. The formation and functioning of the cilia requires the intraflagellar transport (IFT) machinery, a multi-protein complex assembly that orchestrates anterograde and retrograde transport of cilia assembly components and cell signaling factors along the cilia microtubule axoneme*^2^*. Anterograde transport is primarily carried out by the Kinesin-II plus end-directed motor and the associated IFT-A and IFT-B complexes*^2^*. While retrograde transport is carried out by the minus end-directed megadalton-sized cytoplasmic Dynein-2 complex along with IFT-A and IFT-B*^2^*.

Mutations in components of the IFT machinery have been linked to short-rib thoracic dysplasia (SRTD) skeletal ciliopathies, such as asphyxiating thoracic dystrophy (ATD) and short-rib polydactyly syndrome (SRPS)*^3–8^*. The IFT-B complex, central to IFT anterograde trafficking, is composed of the core subcomplex (IFT-B1) components IFT22, IFT25, IFT27, IFT46, IFT52, IFT56, IFT70, IFT74, IFT81, and IFT88, along with the peripheral subcomplex (IFT-B2) subunits IFT20, IFT38, IFT54, IFT57, IFT80, and IFT172*^2, 9^*. IFT52, in particular, is a critical core compoenent that interacts with multiple core and peripheral components and is key to forming and stabilizing the IFT-B complex*^10^*. Mutations in IFT52 lead to destabilization of the IFT-B complex; low levels of full-length IFT52 and other IFT-B complex proteins, such as IFT71, IFT81, and IFT88; and have been shown to disrupt ciliogenesis and result in SRTD*^6, 10–15^*. Similarly, cellular and molecular characterization of cytoplasmic dynein-2 heavy chain 1 (DYNC2H1) and dynein-2 intermediate chain WD repeat-containing protein 34 (WDR34) mutations and depletions revealed that the IFT system was compromised leading to the inhibition of cilia formation and/or shorter non-functional cilia that accumulated IFT-A and IFT-B components at the tips of cilia due to defective retrograde trafficking*^16–19^*. Defects in IFT also disrupt ciliary signaling pathways, such as Sonic hedgehog (SHH) signaling, that are critical for embryonic development and bone formation*^20^*.

Pharmacological targeting of ciliogenesis and cilia signaling have been proposed as viable approaches towards defining therapeutics for ciliopathies*^21, 22^*. As an example, Yang et al.*^23^* analyzed CYLD knockout mice with reduced levels of ciliated cells and overall shorter cilia and determined that the histone deacetylase 6 (HDAC6) inhibitors CAY10603*^24^* and Tubastatin A*^25^* could both increase cilia length, but not induce ciliogenesis. Recently, He et al.*^26^* demonstrated that the CDK4/6 inhibitor Abemaciclib*^27^* restored proper cilia signaling in ciliopathy Joubert Syndrome cells with defective axoneme polyglutamylation, a critical process for regulating cilia length and signaling. In our previous study, we demonstrated that treating retinal pigment epithelial cells with the IFT inhibitor Ciliobrevin D*^28^* led to reduced ciliogenesis and defective, shorter cilia in cells that maintained primary cilia*^29^*. Further, the small molecule MI-181*^30, 31^* could ameliorate these ciliary defects by inducing ciliogenesis and increasing the length of primary cilia*^29^*. Additionally, MI-181 reversed motile multi-ciliated cell ciliogenesis and cilia length defects in a cigarette smoke exposed airway epithelial model*^32^*. However, these studies did not test these compounds within the context of skeletal ciliopathies.

Currently, there are no viable disease-modifying treatments for SRTD. Therefore, it is imperative to define potential pathways and lead molecules that can be leveraged to develop supportive medications to treat and improve the outcomes of SRTD patient non-lethal ciliopathies. To begin to address this need, we utilized SRTD patient-derived fibroblasts with compound heterozygous IFT52 mutations, to test the potential of MI-181 to ameliorate the SRTD ciliary defects. We report that treatment with MI-181 led to an increase in the percentage of ciliated SRTD fibroblasts, an increase in cilia length, and an increase of the SHH signaling factor pSmo within cilia.

## RESULTS

### MI-181 induces ciliogenesis and cilia length extension in skeletal ciliopathy fibroblasts

Mutations in components of the IFT machinery lead to defective or absent primary cilia and cause SRTD*^3–8, 15, 19, 33^*. Our prior study demonstrated that the small molecule MI-181 restored ciliation and near-normal cilia length in retinal pigment epithelial cells with a compromised IFT system*^29^*. This led us to ask if MI-181 could restore ciliation and cilia length in SRTD patient fibroblasts. To do this, we obtained deidentified fibroblasts from a normal patient (R92-308) and a patient diagnosed with SRTD (R98-277B) from the International Skeletal Dysplasia Registry (Fig. 1a)*^6, 15^*. The SRTD patient had compound heterozygous mutations that mapped to the IFT-B complex component intraflagellar transport protein 52 (IFT52); the copy from the father had the DNA change c.595G>A, leading to a mutant p.Ala199Thr protein, and the copy from the mother had the DNA change c.878delT that led to a truncated p.Leu293ArgfsTer21 protein (Fig. 1a-c)*^6,15^*. The p.Ala199Thr mutation is within the IFT52 GldG intraflagellar transport (GIFT) domain, and although molecular modeling does not indicate a disruption to its interaction with other IFT-B components, immunoprecipitations show that it disrupts formation of the IFT-B complex (Fig. 1a-f)*^6, 14, 15^*. The truncated p.Leu293ArgfsTer21 protein lacks most of its middle region and the C-terminus, eliminating its binding to IFT46 (Fig. 1a-g)*^6, 14, 15^*.

**Fig. 1.**
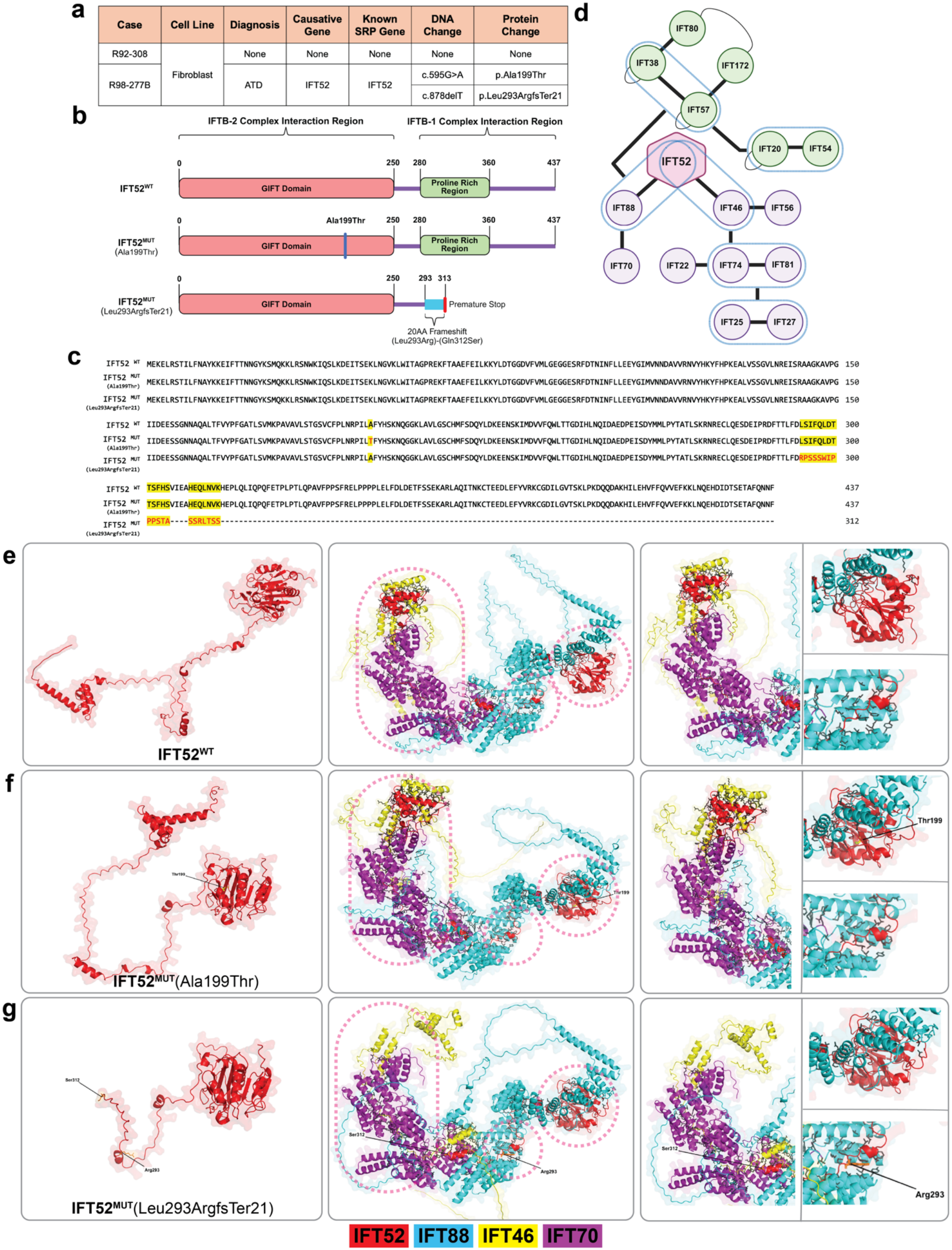
Mutation of human IFT52 in SRTD patient-derived cells. (**a**) Information on normal (R92-308) and IFT52-mutant SRTD (R98-277B) patient-derived fibroblasts used in this study. (**b**) Schematic of the domain organization of human IFT52^WT^ and mutants IFT52^MUT^(Ala199Thr) and IFT52^MUT^(Leu293ArgfsTer21). (**c**) Amino acid sequence alignment of human IFT52^WT^ and mutants IFT52^MUT^(Ala199Thr) and IFT52^MUT^(Leu293ArgfsTer21). Amino acids highlighted in yellow vary between WT and mutant IFT52. Amino acids in red indicate novel amino acids not found in IFT52^WT^, which are produced as a result of a frameshift. (**d**) Schematic of the interactions between IFT52 and IFT-B complex components, including IFT-B1 core subcomplex (pink spheres) and IFT-B2 peripheral subcomplex components (green spheres). (**e-g**) Left panels: AlphaFold3 structures of IFT52^WT^ and mutants IFT52^MUT^(Ala199Thr) and IFT52^MUT^(Leu293ArgfsTer21) were generated using UniProt ID Q9Y366 and annotated using PyMOL. Center panels: complex structures of IFT52^MUT^(Ala199Thr) and IFT52^MUT^(Leu293ArgfsTer21) interacting with IFT88 (cyan), IFT46 (yellow), and IFT70 (magenta) were generated using AlphaFold3 (UniProt IDs IFT52:Q9Y366, IFT88:Q13099, IFT46:Q9NQC8, IFT70:Q8N4P2) and annotated with PyMOL. Right panels: zoomed views of key IFT52 (WT and mutant) interaction sites circled in the center panels.

Normal and SRTD cells were then analyzed to determine the percentage of ciliated cells and the average size of their cilia in the presence or absence of MI-181. Briefly, cells were serum-starved to induce ciliogenesis and simultaneously treated with DMSO control vehicle or MI-181 (10 nM or 50 nM) for 24 hours (Fig. 2a). Cells were then fixed and stained with the DNA stain Hoechst 33342 to visualize the nuclei, with anti-ARL13B antibodies to visualize cilia, and with anti-Pericentrin antibodies to visualize the base of the cilia (Fig. 2b, c). The cells were then imaged using immunofluorescence (IF) microscopy. We quantified the percentage of ciliated cells (number of nuclei + cilia-positive cells divided by the total number of nuclei) and the average length of cilia (ARL13B signal) for each condition using automated AI image analysis models (Fig. 2d, e). These analyses provided several insights. First, consistent with our previous analysis*^6, 15^*, the percentage of ciliated cells was lower in SRTD fibroblasts (59.29 ± 4.55%) compared to normal fibroblasts (77.90 ± 3.27%) (Fig. 2d). Also consistently*^6, 15^*, the cilia length was shorter in SRTD fibroblasts (2.65 ± 0.11 μm) compared to normal fibroblasts (4.12 ± 0.61 μm) (Fig. 2e). Second, treatment of SRTD fibroblasts with 50 nM MI-181 increased the percentage of SRTD cells that formed cilia compared to the control DMSO treatment; MI-181-treated (75.79 ± 2.79%) compared to DMSO-treated (59.29 ± 4.55%) (Fig. 2d). Similarly, treatment of SRTD fibroblasts with 50 nM MI-181 increased the length of cilia compared to the control DMSO treatment; MI-181-treated (3.88 ± 0.44 μm) compared to DMSO-treated (2.65 ± 0.11 μm) (Fig. 2e). Together, these data show that MI-181-treatment induces an increase in ciliated cells and cilia length in SRTD fibroblasts.

**Fig. 2.**
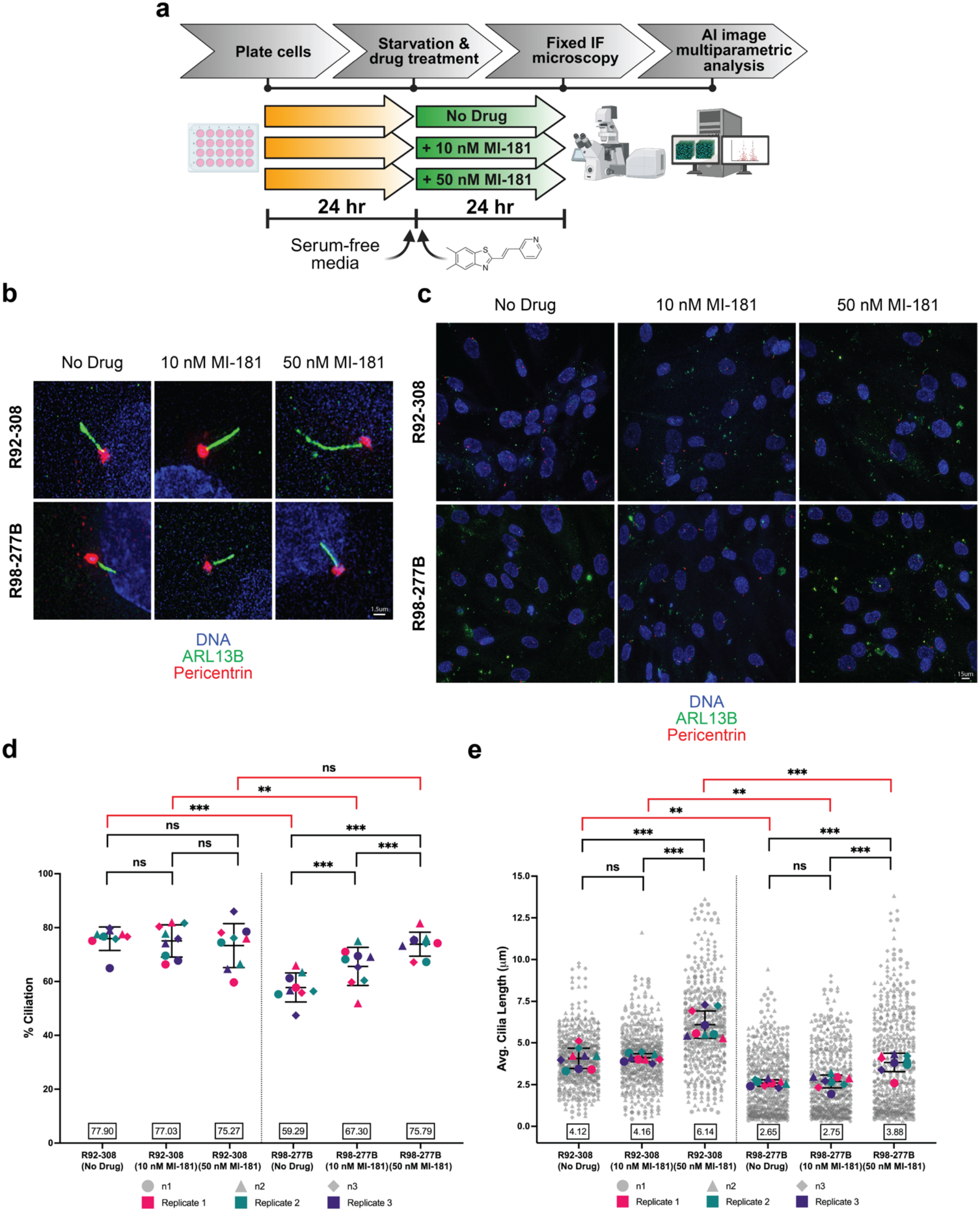
MI-181 induces ciliogenesis and increases cilia length in IFT52-mutant SRTD fibroblasts. (**a**) Schematic of the experimental process for experiments conducted in (b-d). (**b, c**) Immunofluorescence (IF) microscopy of normal (R92-308) and SRTD (R98-277B) patient-derived fibroblast cells. Cells were induced to form cilia by serum-withdrawal and simultaneously treated with DMSO (no drug) or the indicated concentration of MI-181 (10 nM or 50 nM) for 24 hours. Cells wee then fixed, and stained for DNA (Hoechst 33342, blue), the ciliary base (anti-Pericentrin antibody, red), and the cilia axoneme (anti-ARL13B antibody, green). Scale bars indicate 1.5 μm for (b) and 15 μm for (c). (**d**) Quantitative analysis of the percentage of ciliated cells (y-axis) for each cell line and treatment (x-axis). n=3 with 3 technical replicates each for a total of >900 cells per condition. Data are represented as the average ± standard deviation (SD). Asterisks indicate a statistically significant difference ** p<0.01 and *** p<0.001 between samples. (**e**) Quantitative analysis of the average cilia length (y-axis) for each cell line and treatment (x-axis). n=3 with 3 technical replicates each for a total of 225 individual cilia length measurements per condition. Data are represented as the average ± SD. Asterisks indicate a statistically significant difference ** p<0.01 and *** p<0.001 between samples.

### MI-181 increases the levels of IFT52 at the base of cilia

Prior work showed that the compound heterozygous IFT52 mutations found in SRTD (R98-277B) patient-derived fibroblasts led to destabilization of the IFT-B complex and low levels of full-length IFT52 and other IFT-B complex proteins, such as IFT81 and IFT88*^6, 15^*. Therefore, we sought to determine whether MI-181 treatment would stabilize IFT52. Normal and SRTD cells were induced to ciliate and treated with DMSO control vehicle or 50 nM MI-181 for 24 hours (Fig. 3a). Protein samples were then prepared and analyzed by immunoblotting with anti-IFT52 antibodies (Fig. 3b). Consistent with the prior study, SRTD cells (R98-277B) showed low levels of IFT52 compared to normal cells (R92-308) (Fig. 3b). Additionally, the treatment of these cells with MI-181 did not lead to an increase in IFT52 levels (Fig. 3b). IFT52 is critical for forming IFT complexes at the ciliary base before they enter the ciliary axoneme and is detectable primarily at the base of cilia*^12^*. The localization of mutant IFT52 (p.Ala199Thr + p.Leu293ArgfsTer21) in SRTD (R98-277B) patient-derived fibroblasts had not been previously analyzed. This prompted us to analyze IFT52 localization in SRTD patient-derived fibroblasts with and without MI-181 treatment. Normal and SRTD cells were induced to ciliate and treated with DMSO control vehicle or 50 nM MI-181 for 24 hours (Fig. 3a). Cells were then fixed and stained for ARL13B (anti-ARL13B antibodies) to visualize cilia and with anti-IFT52 polyclonal antibodies to visualize IFT52, and imaged by IF microscopy (Fig. 3c). The IFT52 total fluorescence intensity (TFI) at the base of the cilia was then quantified for each condition (Fig. 3d). This data showed that normal and SRTD cells maintained similar levels of IFT52 at the base of the cilia (Fig. 3d). Importantly, SRTD cells treated with MI-181 had increased levels of IFT52 at the base of cilia compared to SRTD cells treated with DMSO (Fig. 3d). The same trend was seen in normal cells treated with either MI-181 or DMSO (Fig. 3d). Together these results indicate that MI-181 can increase the level of IFT52 at the base of cilia in normal and SRTD cells.

**Fig. 3.**
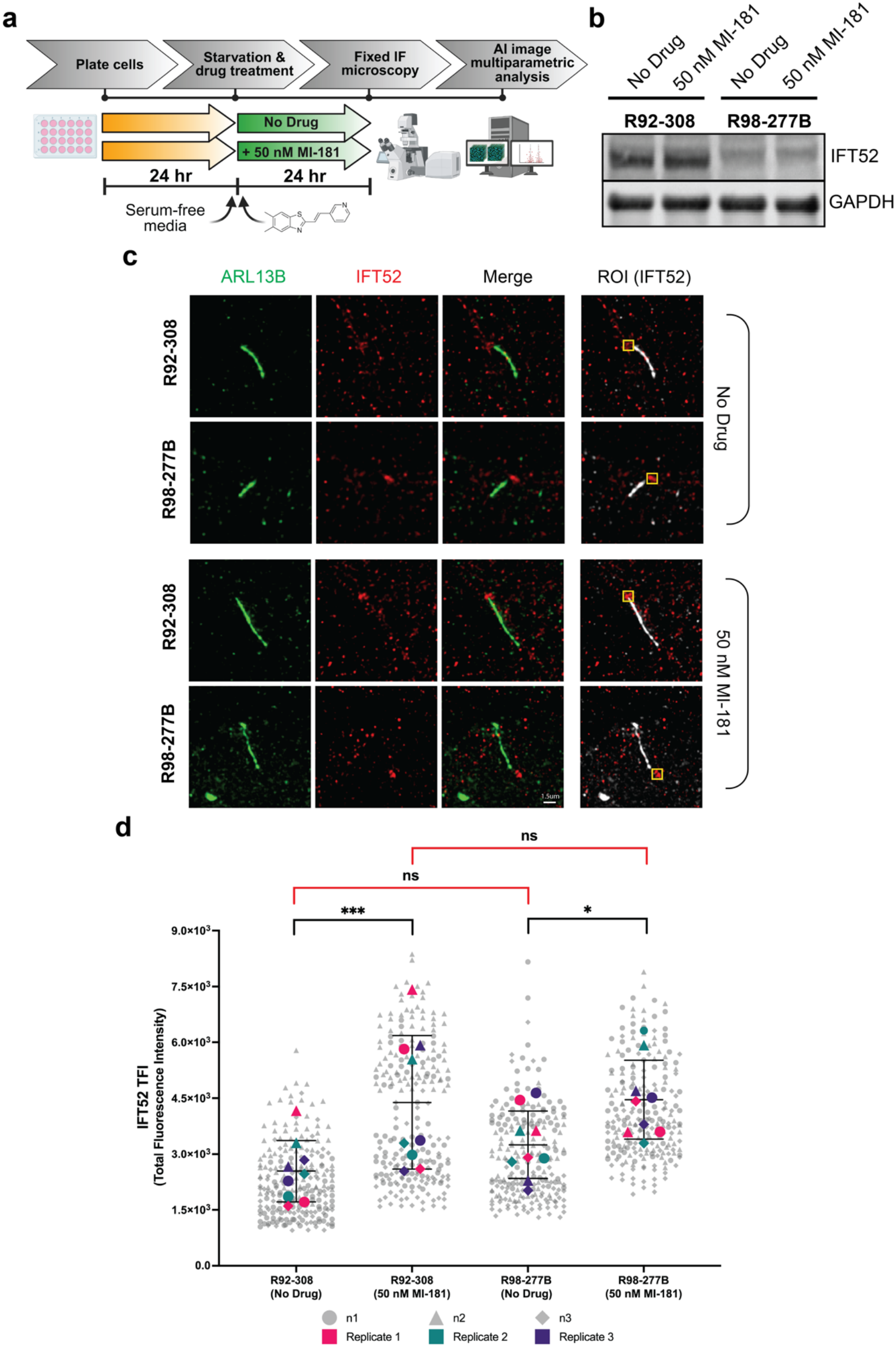
MI-181 enhances IFT52 localization to the ciliary base in normal and IFT52-mutant SRTD fibroblasts. (**a**) Schematic of the experimental process for experiments conducted in (b-c). **(b)** Immunoblot analysis of protein samples from Normal (R92-308) and SRTD (R98-277B) patient-derived fibroblast cells that were induced to form cilia by serum-withdrawal and simultaneously treated with DMSO (no drug) or 50 nM MI-181 for 24 hours. The blots were probed for IFT52 (anti-IFT52 antibody) and the Gapdh loading control (anti-Gapdh antibody). **(c)** Same as in (b), except that cells were fixed and stained for IFT52 (anti-IFT52 antibody, red) and the cilia axoneme (anti-ARL13B antibody, green) and analyzed by IF microscopy. Scale bars indicate 1.5 μm. (**d**) Quantitative analysis of the total fluorescence intensity (TFI) of IFT52 at the ciliary base region of interest (ROI, 1 μm x 1 μm square) (y-axis) for each cell line and treatment (x-axis). n=3 with 3 technical replicates each for a total of 225 cells per condition. Data are represented as the average ± standard deviation (SD). Asterisks indicate a statistically significant difference * p<0.05 and *** p<0.001 between samples.

### Overexpression of IFT52 ameliorates IFT52 mutation defects in SRTD fibroblasts

Next, we sought to determine whether introducing WT IFT52 into IFT52-mutant SRTD fibroblasts would ameliorate the ciliation and cilia length defects in these cells and whether MI-181 treatment could enhance the effect. WT GFP-IFT52 was electroporated into normal (R92-308) and SRTD (R98-277B) cells, which were then analyzed to determine the percentage of ciliated cells and the average ciliary length in the presence or absence of 50 nM MI-181. The cells were fixed and stained with the DNA stain Hoechst 33342 to visualize the nuclei, with anti-Acetylated Tubulin antibodies to visualize cilia, with anti-Pericentrin antibodies to visualize the base of the cilia, and the introduced WT GFP-IFT52 was visualized by GFP fluorescence (Fig. 4b, c). The percentage of ciliated cells and the average cilia length were quantified for each condition (Fig. 4d, e). These analyses provided several insights. First, overexpression of WT GFP-IFT52 in normal fibroblasts decreased the percentage of cells observed to be ciliated in prior experiments (normal fibroblasts 77.90 ± 3.27%) compared to normal fibroblasts overexpressing WT GFP-IFT52 (50.55 ± 2.52%), indicating a dominant-negative effect (Fig. 2d and 4d). Interestingly, MI-181 treatment was able to ameliorate this ciliation defect; percent ciliation in normal fibroblasts overexpressing WT GFP-IFT52 50.55 ± 2.52% compared to normal fibroblasts overexpressing WT GFP-IFT52 + MI-181 treatment 62.35 ± 7.08% (Fig. 4d). Second, the introduction of WT GFP-IFT52 into IFT52-mutant SRTD fibroblasts led to an increase in cilia length from what was observed in prior experiments; cilia length of IFT52-mutant SRTD fibroblasts was 2.65 ± 0.11 μm, compared to 3.93 ± 0.05 μm in cells overexpressing WT GFP-IFT52 (Fig. 2e and 4e). Further, the treatment of WT GFP-IFT52-overexpressing SRTD fibroblasts with MI-181 led to an increase in cilia length: 3.93 ± 0.05 μm in cells overexpressing WT GFP-IFT52 compared to 5.62 ± 0.29 μm in cells overexpressing WT GFP-IFT52 + MI-181 treatment (Fig. 4e). Together, these results indicate that WT GFP-IFT52 overexpression in IFT52-mutant SRTD fibroblasts ameliorates their cilia length defects and that MI-181 enhances this effect.

**Fig. 4.**
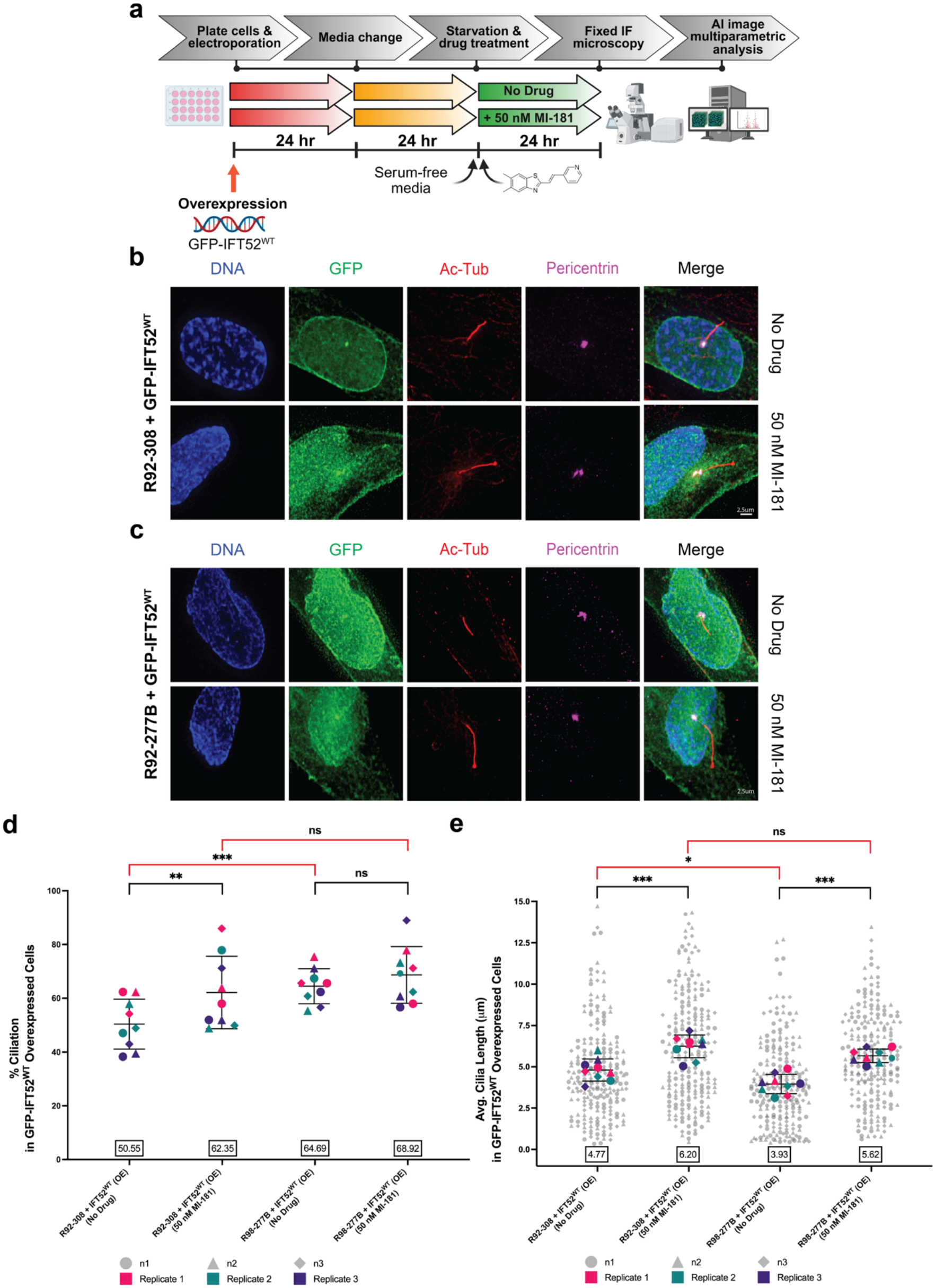
Overexpression of WT GFP-IFT52 ameliorates cilia length defects in IFT52-mutant SRTD fibroblasts, and this amelioration is enhanced with MI-181 treatment. (**a**) Schematic of the experimental process for experiments conducted in (b-c). (**b, c**) IF microscopy of normal (R92-308) and SRTD (R98-277B) patient-derived fibroblasts. Cells were electroporated with a full-length WT GFP-IFT52 expression vector, allowed to recover for 48 hours, and induced to form cilia by serum-withdrawal and simultaneously treated with DMSO (no drug) or 50 nM MI-181 for 24 hours. Cells were then fixed and stained for DNA (Hoechst 33342, blue), the ciliary base (anti-Pericentrin antibody, magenta), and the ciliary axoneme (anti-Acetylated Tubulin antibody, red). The introduced WT GFP-IFT52 was visualized by GFP fluorescence (green). Scale bars indicate 2.5 μm. (**d**) Quantitative analysis of the percent ciliated cells (y-axis) for each cell line and treatment (x-axis). n=3 with 3 technical replicates each for a total of >330 cells per condition. Data are represented as the average ± standard deviation (SD). Asterisks indicate a statistically significant difference ** p<0.01 and *** p<0.001 between samples. (**e**) Quantitative analysis of the average cilia length (y-axis) for each cell line and treatment (x-axis). n=3 with 3 technical replicates each for a total of 225 individual cilia length measurements per condition. Data are represented as the average ± SD. Asterisks indicate a statistically significant difference * p<0.05 and *** p<0.001 between samples.

### MI-181 enhances IFT88 localization within cilia in SRTD fibroblasts

Prior work showed that IFT52-mutant patient-derived fibroblasts (R98-277B) displayed lower levels of the IFT-B1 subcomplex protein IFT88 compared to control fibroblasts*^15^*. Therefore, we sought to determine whether MI-181 treatment would lead to the stabilization of IFT88. Normal (R92-308) and SRTD (R98-277B) cells were induced to ciliate and treated with DMSO vehicle control or 50 nM MI-181 for 24 hours; protein samples were analyzed by immunoblotting with anti-IFT88 antibodies (Fig. 5a,b). Consistent with the prior study, SRTD cells showed low levels of IFT88 compared to normal cells (Fig. 5b). However, the treatment of these cells with MI-181 did not lead to an increase in IFT88 levels (Fig. 5b). IFT88 is critical for forming IFT-B complexes and is detectable primarily within the cilia*^34, 35^*. Therefore, we asked if MI-181 could enhance IFT88 localization within cilia. Normal and SRTD cells were induced to ciliate and treated with DMSO control vehicle or 50 nM MI-181 for 24 hours (Fig. 5a). Cells were then fixed and stained for ARL13B (anti-ARL13B antibodies) to visualize cilia and with anti-IFT88 polyclonal antibodies to visualize IFT88, and imaged by IF microscopy (Fig. 5c). The IFT88 total fluorescence intensity (TFI) within cilia was then quantified for each condition (Fig. 5d). This data showed that SRTD cells maintained lower levels of IFT88 within cilia compared to normal cells (Fig. 5d). Additionally, SRTD cells treated with MI-181 had increased levels of IFT88 within cilia compared to cells treated with DMSO (Fig. 5d). The same trend was seen in normal cells treated with either MI-181 or DMSO (Fig. 5d). Together, these results indicate that MI-181 can enhance IFT88 ciliary localization in normal and SRTD cells.

**Fig. 5.**
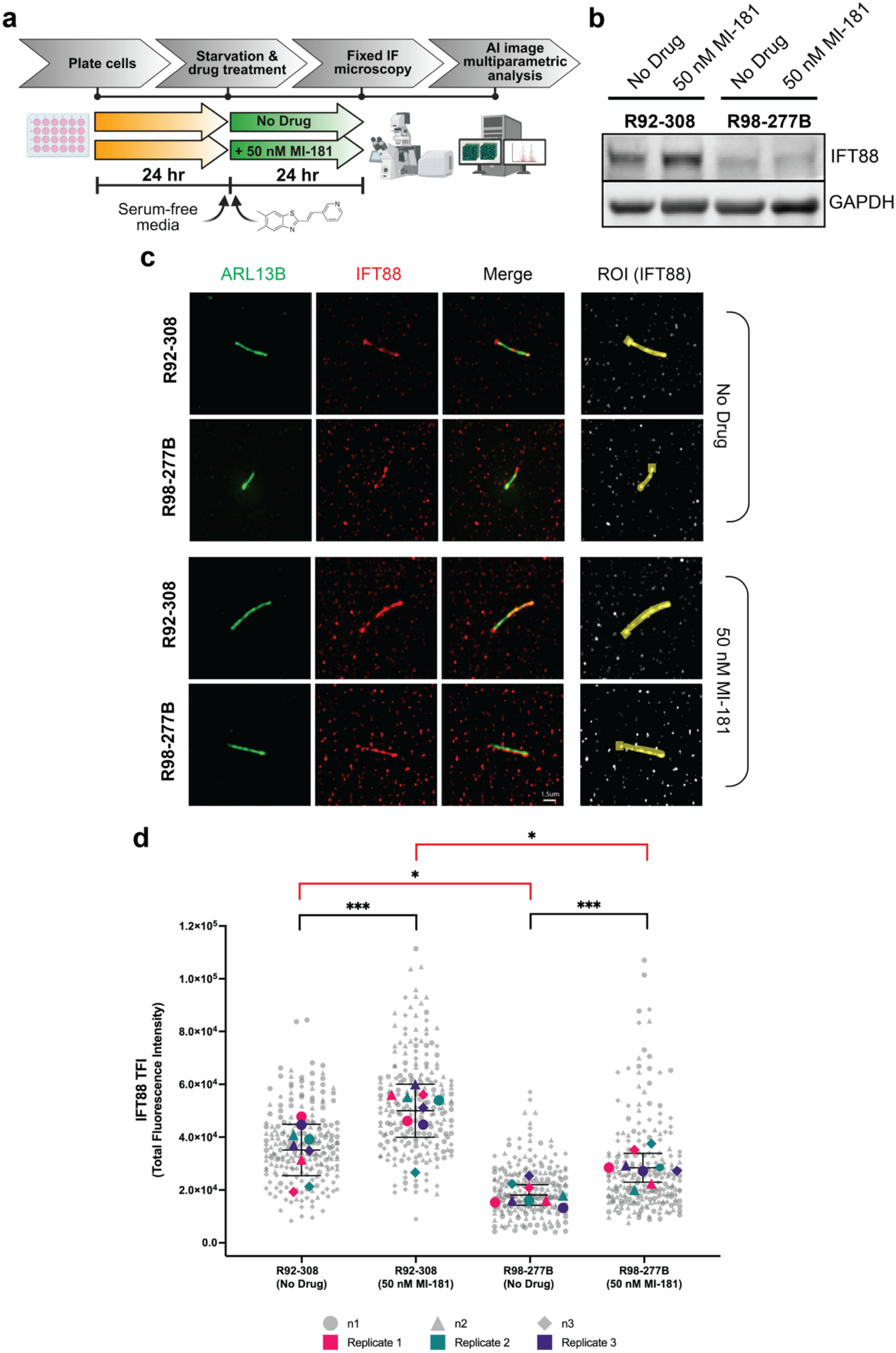
MI-181 enhances IFT88 localization within cilia in normal and IFT52-mutant SRTD fibroblasts. (**a**) Schematic of the experimental process for experiments conducted in (b-c). **(b**) Immunoblot analysis of protein samples from normal (R92-308) and SRTD (R98-277B) patient-derived fibroblast cells that were induced to form cilia by serum-withdrawal and simultaneously treated with DMSO (no drug) or 50 nM MI-181 for 24 hours. The blots were probed for IFT88 (anti-IFT88 antibody) and the Gapdh loading control (anti-Gapdh antibody). (**c**) Same as in (b), except that cells were fixed and stained for IFT88 (anti-IFT88 antibody, red) and the ciliary axoneme (anti-ARL13B antibody, green) and analyzed by IF microscopy. Scale bars indicate 1.5 μm. (**d**) Quantitative analysis of the total fluorescence intensity (TFI) of IFT88 within the ciliary region of interest (ROI) (y-axis) for each cell line and treatment (x-axis). n=3 with 3 technical replicates each for a total of 225 cells per condition. Data are represented as the average ± standard deviation (SD). Asterisks indicate a statistically significant difference * p<0.05 and *** p<0.001 between samples.

### MI-181 enhances SHH signal transducer pSmo levels within SRTD fibroblast cilia

The SHH signaling pathway is crucial for developmental programs in skeletal formation*^20^*. Functional primary cilia are essential for SHH signaling, and mutations in the IFT machinery lead to decreased SHH signaling, defective or nonexistent cilia, and skeletal ciliopathies*^20^*. Therefore, we sought to determine if SRTD fibroblasts were defective for SHH signaling and whether MI-181 could restore SHH signaling. Normal and SRTD fibroblasts were treated with or without 50 nM MI-181 or the Sonic Hedgehog Signaling Agonist (SAG) to activate the SHH signaling pathway (Fig. 6a); in functional cilia, the Smoothened (Smo) receptor is phosphorylated and localizes within the primary cilia via IFT*^36–38^*. The cells were then fixed and stained with anti-ARL13B antibodies to visualize cilia and with anti-pSmo antibodies to visualize phospho-Smoothened, and imaged by IF microscopy (Fig. 6b, c). The images were then used to quantify the pSmo total fluorescence intensity (TFI) within cilia for each condition (Fig. 6d). This analysis revealed that in both normal and SRTD cells, SAG treatment led to an increase in pSmo levels within cilia (Fig. 6d). Further, SRTD fibroblasts treated with MI-181 showed similar ciliary pSmo levels as those seen with SAG activation (Fig. 6d). Together, these results indicated that SRTD fibroblasts harbored lower levels of pSmo, a critical signaling transducer in the SHH signaling pathway, in cilia, and that MI-181 elevated pSmo levels in cilia.

**Fig. 6.**
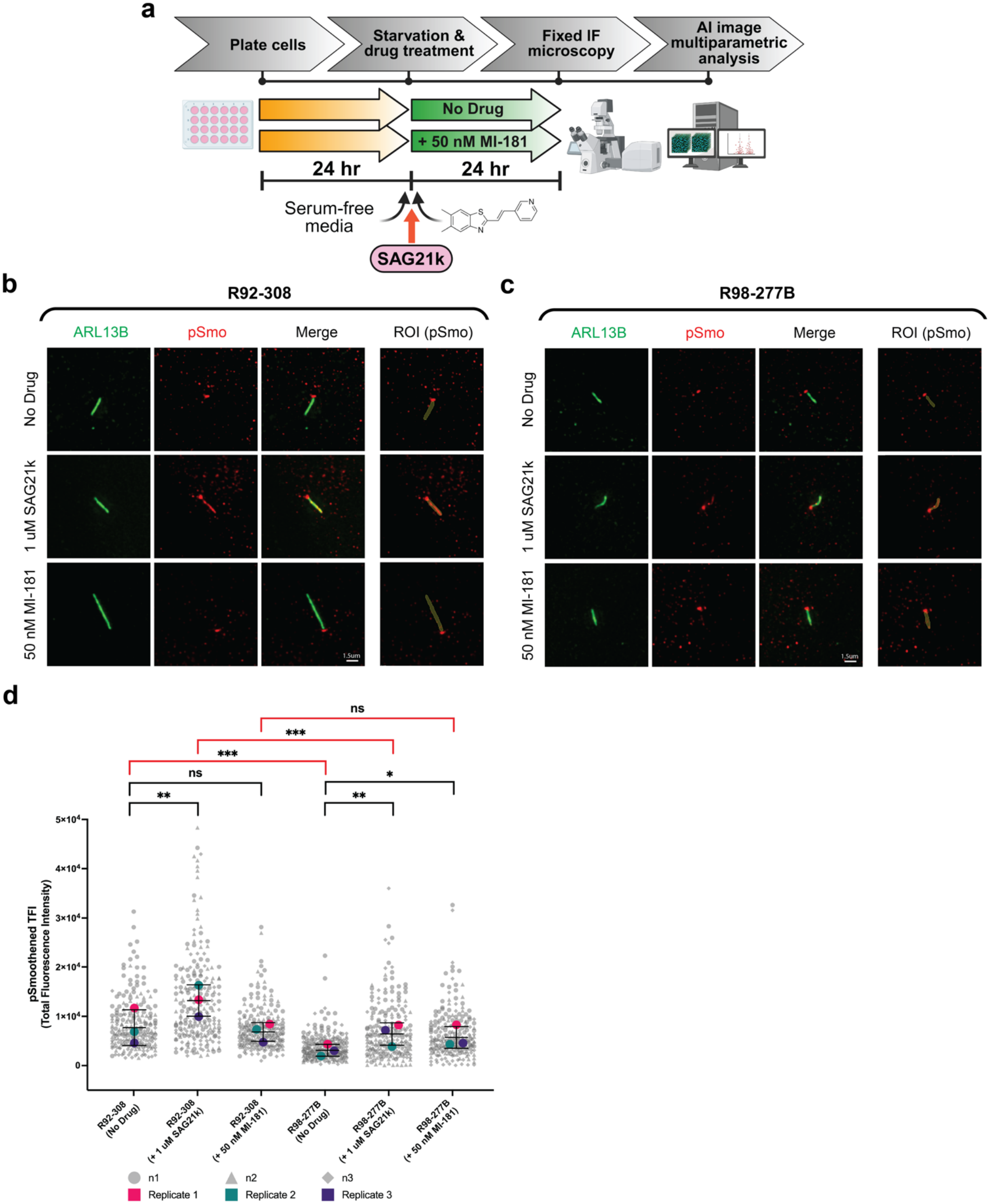
MI-181 enhances phosphorylated Smoothened (pSmo) within cilia in IFT52-mutant SRTD fibroblasts. (**a**) Schematic of the experimental process for experiments conducted in (b-d). **(b, c**) Normal (R92-308) and SRTD (R98-277B) patient-derived fibroblasts were induced to form cilia by serum-withdrawal and simultaneously treated with DMSO (no drug), 50 nM MI-181, or 1 μM SAG21k for 24 hours. The cells were then fixed and stained for pSmo (anti-pSmo antibody, red) and the ciliary axoneme (anti-ARL13B antibody, green). Scale bars indicate 1.5 μm. (**d**) Quantitative analysis of the total fluorescence intensity (TFI) of pSmo within the cilia region of interest (ROI) (y-axis) for each cell line and treatment (x-axis). n=3 with 3 technical replicates each for a total of 225 individual pSmo ROI measurements per condition. Data are represented as the average ± SD. Asterisks a statistically significant difference * p<0.05, ** p<0.01, and *** p<0.001 between samples.

## DISCUSSION

SRTD skeletal ciliopathies, such as ATD and SRPS, are rare recessive disorders caused by mutations in the intraflagellar transport machinery that lead to defective or absent cilia and disrupt key signaling pathways critical to developmental processes. Although considerable work has focused on understanding the underlying molecular mechanisms of these diseases, fewer studies have focused on defining potential therapeutics to enhance survivors’ quality of life. Here, we tested whether the small drug-like molecule MI-181 could ameliorate the ciliation, cilia length, and signaling defects present in patient-derived SRTD fibroblasts. This study uncovered several important observations. First, the percentage of ciliated cells in SRTD fibroblast cultures was lower than in normal fibroblast cultures, and MI-181 treatment increased ciliation. Second, SRTD ciliated cells had defective, shorter cilia than normal fibroblasts, and MI-181 treatment rescued these defects. Third, consistent with SRTD-mapped causative mutations in IFT52, overexpression of full-length wildtype IFT52 counteracted ciliogenesis and shorter cilia defects to levels similar to MI-181 treatment alone. Fourth, whereas SRTD fibroblasts showed low levels of the SHH signaling factor pSmo, MI-181 treatment increased pSmo levels within cilia. Together, these data indicate that MI-181 can ameliorate ciliogenesis, cilia length, and cilia signaling factor localization defects in IFT52 mutant SRTD patient fibroblasts.

While MI-181 shows promise in relieving SRTD fibroblast ciliary defects, its mechanism of action is still being explored. MI-181 treatment likely generates soluble tubulin monomers, which may help alleviate deficiencies in building the ciliary axoneme to its normal length. However, it remains unclear how this would affect anterograde transport by the IFT machinery. Future studies exploring how modulating the levels of tubulin and other cilia building factors affects ciliogenesis, cilia length, and IFT complex dynamics should provide insight. Although our study shows proof-of-concept that MI-181 can be used to ameliorate ciliogenesis and ciliary defects in IFT52 mutant SRTD patient fibroblasts, future studies should be aimed at analyzing its effect on SRTD patient cell populations derived from tissues that are sites of secondary (extraskeletal) ciliopathies, such as renal tubular epithelial cells in nephronophthisis, and biliary epithelial cells in congenital hepatic fibrosis.

## METHODS

### Human Normal and Skeletal Ciliopathy Fibroblasts

Deidentified SRTD (R98-277B) and normal (R92-308) fibroblasts were obtained from the UCLA International Skeletal Dysplasia Registry (ISDR). SRTD fibroblasts and their associated exome sequencing and variant identification were previously reported*^6, 15^*.

### Normal and SRTD Fibroblast Growth and Treatment Conditions

SRTD and normal fibroblasts were grown in DMEM/F-12, 10% fetal bovine serum, and 5% CO_2_ at 37°C. Fibroblasts were treated with control DMSO vehicle, 10 nM or 50 nM MI-181 (Enamine, Monmouth Jct, NJ, USA), or 1 μM SAG21k (BioTechne R&D Systems, Minneapolis, MN, USA) for the indicated time period prior to immunoblot analysis and imaging by immunofluorescence (IF) microscopy. Supplemental Table S1 lists medias, chemicals, antibodies, and software used in this study and their associated information.

### IFT52 Overexpression

Synthesized full length human IFT52 cDNA sequence (Twist Biosciences, South San Francisco, CA, USA) was cloned into the pGLAP1 vector backbone to generate a GFP-IFT52 fusion as described previously*^39, 40^*. The GFP-IFT52 vector was electroporated into patient normal and SRTD fibroblasts using the Bio-Rad Gene Pulser Xcell Electroporation System (Bio-Rad, Hercules, CA, USA). Cells were electroporated at 1×10*^6^* cells/ml using a 300v square wave single pulse for 25 ms in a 4 mm cuvette in Bio-Rad Gene Pulser® Electroporation Buffer. Cells were cultured in DMEM/F12 1:1 with 10% FBS in 5% CO_2_ at 37 °C for 24 hours, media was changed and cells were grown for an additional 24 hours and then ciliated and treated with indicated compounds for 24 hours.

### Immunofluorescence Microscopy and Image Analysis

SRTD and normal fibroblasts were fixed and prepared for IF microscopy as described previously*^41^*. A Leica MICA microscope (Leica Microsystems, Deerfield, IL, USA), 63x/1.40 NA oil objective, Leica Application Suite X software) was used to image the cells and images were exported as .tiff files. For each figure, three independent experiments were run (n1-3) with three replicates in each experiment. 25 cilia were analyzed per replicate for a total of 225 per condition over all three experiments. Length measurements were taken using the LASX linear measurement tool. Aivia AI Image Analysis Software (version 15.0.0) was used to measure the total relative fluorescence intensity (TFI) of IFT52, IFT88, or pSmo within or at the base of cilia. To measure base intensity, a 1x1 µm box was drawn at the base of the cilia and the TFI was recorded. To measure TFI within the cilia, a pixel classifier was trained on the ARL13B channel to define the cilia. A cell count recipe was then designed for the classifier to identify the cilia and record the TFI. To measure percent ciliation, 100 cells were taken per replicate, and the number of ciliated cells were counted. In cells with IFT52 overexpression, successfully transfected cells were imaged until 25 ciliated cells were found per replicate. The percent ciliation was calculated by comparing the 25 ciliated cells to the total number of transfected cells imaged.

### SDS–PAGE and Immunoblotting

To harvest cells, media was removed and cells were lifted using cell dissociation solution (5% glycerol, 1 mM EGTA, 1 mM EDTA in PBS) for 15 min at 37°C. The cells were pelleted by centrifugation at 2700 rpm for 6 min. To generate lysate, supernatant was removed and the cell pellets were resuspended in lysis buffer (50 mM Tris pH 7.4, 200 mM KCl, 1 mM EDTA, 1 mM MgCl_2_, 10% glycerol, protease inhibitor cocktail, .2% NP40). Cells were kept on ice and lysed by vortexing for 5 s every 2 min, 8 times total. Cell debris was removed by centrifuging at 13300 rpm at 4°C for 10 min. Lysates were prepared for western blotting via addition of DTT/SDS loading buffer and boiling for 10 min. The lysates were run on 4–20% 15-well SDS–PAGE gels at 120V in TGS (25 mM Tris, 192 mM glycine, 0.1% SDS) and transferred to PVDF membranes in Towbin buffer (25 mM Tris, 192 mM glycine, 20% methanol). Membranes were blocked for 1 hour at RT in Intercept® Blocking Buffer TBS. Primary antibodies were applied overnight at 4°C except for anti-IFT52 which was applied for 1 hour at RT. Blots were washed three times with 0.1% Tween-20 in PBS, 5 min each at RT. LICORbio secondary antibodies were applied for 25 min at RT and the blots were washed three times for 5 min each. A final wash with PBS was performed and the blots were dried and scanned on the Sapphire FL Biomolecular Imager. See supplemental Table S1 for antibodies used and their dilutions.

### Molecular Modeling

To construct four-protein complex structure models with IFT52 (WT or Mutants), IFT88, IFT46 and IFT70, protein coding sequences were obtained from UniProt IDs: IFT52:Q9Y366, IFT88:Q13099, IFT46:Q9NQC8, and IFT70:Q8N4P2. IFT52 mutant sequences were manually adjusted using the original full-length coding sequence. A multimer job was run on the AlphaFold Server, powered by AlphaFold3, using these coding sequences. The resulting complex structure models were downloaded and annotated using PyMOL (3.1.0).

### Antibodies

The following antibodies were used to stain for the base of cilia, cilia axoneme, cilia signaling factors, and IFT machinery: anti-Acetylated Tubulin (Cat#T6793 Sigma-Aldrich, Burlington, MA, USA, and Cat#ab179484 Abcam, Waltham, MA, USA), anti-Pericentrin (Cat#NB100-61071 Novus Biologicals, Centennial, CO, USA), anti-IFT52 (Cat#17534-1-AP, Proteintech, Rosemont, IL, USA), anti-IFT88 (Cat#13967-1-AP and 60227-1g, Proteintech), anti-pSmo (Cat#7TM0239A-IC, 7TM Antibodies, Jenna, Germany), and anti-ARL13B-488 (Cat#CL488-30332, Thermo Fisher Scientific, West Hills, CA, USA).

### Statistical Analyses

All statistical analyses were performed in R (2026.11.0+203). For cilia length and TFI measurements, the mean was calculated for each coverslip and analyzed using linear mixed-effects models (LMMs). Cell line, treatment, and their interactions were included as fixed effects, with plate identity included as a random intercept. Model assumptions of normality and homogeneity of variance were assessed using Q–Q plots and residual-versus-fitted plots.

Log transformations were applied when appropriate. The significance of fixed effects was assessed using Type III ANOVA, followed by pairwise comparisons of estimated marginal means using Satterthwaite’s method for degrees of freedom and Šidák correction for multiple 15 comparisons. For percent ciliation, the numbers of ciliated (positive) and non-ciliated (negative) cells on each coverslip were analyzed using generalized linear mixed-effects models (GLMMs). The same fixed and random effects were used. Model assumptions were assessed using simulation-based residual diagnostics implemented in the DHARMa package, including tests for residual uniformity, dispersion, and outliers. Residual distributions across experimental groups were further plotted and examined when necessary. The significance of fixed effects was assessed using Type III Wald chi-square tests, followed by pairwise comparisons of estimated marginal means with Tukey or Šidák correction for multiple comparisons. Statistical significance was defined as p < 0.05, with significance levels indicated as follows: ns, not significant; *, p < 0.05; **, p < 0.01; and ***, p < 0.001.

## ACKNOWLEDGEMENTS

Figures 1b-d, 2a, 3a, 4a, 5a, and 6a were made with BioRender.

## AUTHOR CONTRIBUTIONS

T.V.G, A.A.G., M.A., X.Z., C.N., D.H.C., and J.Z.T. initiated the project, designed experiments, wrote the manuscript, and analyzed results. D.H.C. and L.N. procured the normal and SRTD cell lines and assisted with experiemtal design and editing the manuscript.

## DATA AVAILABILITY

The accompanying Supplemental Material includes Supplemental Table S1 described in the main text. Other data that support the findings of this study are available from the corresponding author upon reasonable request.

