## Supplemental Table S1 for "Pharmacological Amelioration of Ciliary Defects in Short-Rib Thoracic Dysplasia Patient-Derived Cells"

| Reagent | Source | Identifier | Use Specification |
| --- | --- | --- | --- |
| Antibodies | | | |
| Guinea Pig polyclonal anti-ARL13B Coralite® plus 488-conjugated | Proteintech | Cat# CL488-30332<br>RRID: AB_3672847 | IF: 1:500<br>Blot: N/A |
| Mouse monoclonal anti-acetylated-Tubulin | Sigma | Cat# T6793<br>RRID: AB_477585 | IF: 1:250<br>Blot: N/A |
| Rabbit polyclonal anti-IFT88 | Proteintech | Cat# 13967-1-AP<br>RRID: AB_2121979 | IF: 1:200<br>Blot: 1:2000 |
| Rabbit polyclonal anti-IFT52 | Proteintech | Cat# 17534-1-AP<br>RRID: AB_2280005 | IF: 1:100<br>Blot: 1:1000 |
| Rabbit polyclonal anit-pS594/pT597/pS599-SMO | 7TM Antibodies | Cat#7TM0239A-IC<br>RRID: N/A | IF: 1:500<br>Blot: N/A |
| Rabbit polyclonal anti-Pericentrin | Novus Biologicals | Cat# NBP3-35916<br>RRID: N/A | IF: 1:500<br>Blot: N/A |
| Mouse Monoclonal anti-GAPDH | Proteintech | Cat# 60004-1-IG<br>RRID: AB_2107436 | IF: N/A<br>Blot: 1:2000 |
| Donkey polyclonal anti-Rabbit IgG (H+L), Cy3<br>AffiniPure | Jackson ImmunoResearch Labs | Cat# 711-165-152<br>RRID: AB_2307443 | IF: 1:500<br>Blot: N/A |
| Donkey polyclonal anti-Mouse IgG (H+L), Cy3<br>AffiniPure | Jackson ImmunoResearch Labs | Cat# 715-165-151<br>RRID: AB_2315777 | IF: 1:500<br>Blot: N/A |

| | | | |
|---|---|---|---|
| Donkey polyclonal anti-Rabbit IgG (H+L), Cy5<br>AffiniPure | Jackson ImmunoResearch Labs | Cat# 711-175-152<br>RRID: AB_2340607 | IF: 1:500<br>Blot: N/A |
| IRDye 680RD Donkey Anti-Rabbit IgG | LICORbio | Cat# 926-68073<br>RRID: AB_10954442 | IF: N/A<br>Blot: 1:10000 |
| IRDye 680RD Donkey Anti-Chicken IgG | LICORbio | Cat# 926-68075<br>RRID: AB_10974977 | IF: N/A<br>Blot: 1:10000 |
| IRDye 800CW Donkey Anti-Mouse IgG | LICORbio | Cat# 926-32212<br>RRID: AB_621847 | IF: N/A<br>Blot: 1:10000 |
| Chemicals | | | |
| ProLong Gold Antifade Mountant | Thermo Fisher Scientific | Cat# P36934 | |
| Hoechst 33342 | Thermo Fisher Scientific | Cat# H1399<br>CAS: 23491-52-3 | |
| DMSO | Corning | Cat# 25-950-CQC<br>CAS: 67-68-5 | |
| MI-181 | Enamine | Cat# Z46083298 | |
| SAG 21K | BioTechne R&D Systems | Cat# 5282/10 | |
| Cell Culture Materials | | | |
| DMEM/F12 | Cytiva | Cat# SH30023.FS | |
| 10% FBS | Gibco | Cat# 16000044 | |
| Cloning Enzymes and Vectors | | | |
| Gateway LR Clonase II Enzyme mix | Thermo Fisher Scientific | Cat# 11791020 | |
| Gateway BP Clonase II Enzyme mix | Thermo Fisher Scientific | Cat# 11789020 | |

| | | |
|---|---|---|
| pgLAP1 empty | Addgene | Plasmid #19702 |
| Software | | |
| Leica Application Suite (LAS) X | Leica Microsystems | RRID:SCR_013673 |
| GraphPad Prism 11.1.0 | Graphpad | RRID:SCR_002798 |
| Aivia 15.0.0 | Leica Microsystems | https://www.aivia-software.com/ |
| Adobe Illustrator | Adobe | RRID:SCR_010279 |
| Biorender | Biorender | RRID: SCR_018361 |
